# scTAP: A Label-Free Nanolitre-Scale Workflow for High-Sensitivity Single-Cell Proteomics by Mass Spectrometry

**DOI:** 10.64898/2026.12.21.775917

**Authors:** David Hartlmayr, Kartikey Saxena, Arne Hellhund, Jakob Woessmann, Pedro Aragon-Fernandez, Maike W. Nielsen, Atul Anand, Benjamin Furtwängler, Bjarne W. Kristensen, Valdemaras Petrosius, Erwin M. Schoof

**Affiliations:** Department of Biotechnology and Biomedicine, Technical University of Denmark, 2800 Kgs. Lyngby, Denmark; Department of Clinical Medicine and Biotech Research and Innovation Centre, Faculty of Health Sciences, University of Copenhagen, Copenhagen, Denmark; The Bartholin Institute, Department of Pathology, Copenhagen University Hospital, Rigshospitalet

**Author notes:** Corresponding authors: David Hartlmayr, Valdemaras Petrosius, Erwin M. Schoof.

## Abstract

Single-cell proteomics by mass spectrometry (scp-MS) relies on maximizing ion usage during MS acquisition and on minimizing sample losses during sample preparation. Label-free scp-MS initially depended on nanolitre-scale processing to reduce adsorptive peptide losses, whereas the latest generation of mass spectrometers now identifies thousands of proteins per cell, even when processed in microlitre volumes in standard well plates. Nanolitre-scale workflows with dew-point-controlled digestion reduce adsorptive losses and are easy to upscale. However, so far, they have been mainly designed for multiplexed analysis. Here, we present scTAP (single-cell 2,2,2-trifluoroethanol (TFE)-Aided Proteomics), a slide-based workflow with digestion at the dew point, optimized for label-free scp-MS. We investigated how processing volume and master mix composition affect proteome coverage and combined scTAP with wide-window high-resolution MS1-data-independent acquisition (WISH-DIA) methods at 120 to 200 samples per day (SPD). scTAP identified 17% more protein groups per single cell than our established 384-well plate workflow and, applied to a dissociated primary glioblastoma tumour sample, resolved tumour and immune cell types without prior antibody-based enrichment.

## Introduction

In recent years, advances in sample preparation, LC-MS instrumentation, and data analysis have enabled single-cell proteomics by mass spectrometry (scp-MS) to quantify thousands of proteins in individual cells.^1–11^ From its inception, the field has recognized that sample is lost at every step of processing and acquisition.^12–15^ To retain sufficient peptide ions for analysis on less sensitive mass spectrometers preceding the Orbitrap Astral or timsTOF SCP, label-free single-cell workflows initially processed cells in nanolitre volumes, which reduce surface contact and thus adsorptive losses.^12,13,16,17^ Alternatively, single cells have been isolated into well plates and acquisition relied on multiplexing with the addition of a carrier channel.^18,19^ More recently, nanolitre-scale workflows for multiplexed scp-MS have incorporated automated pooling, thereby reducing chemical background and increasing sensitivity.^10,20^

Highly sensitive, fast-scanning mass spectrometers combined with dedicated software^21,22^ now routinely identify thousands of proteins per single cell using label-free data-independent acquisition (DIA) from single cells prepared in µL volumes in standard 384-well plates (384WP).^3,4,6,9,23^ Compared with data-dependent acquisition (DDA), on which isobaric labelling relies, DIA offers superior sensitivity and substantially reduced missing data.^24^ Beyond label-free approaches, DIA has been combined with non-isobaric labelling for multiplexed analysis of single cells, albeit at the cost of increased spectral complexity, as each peptide is represented by multiple labelled precursors.^25–27^

For high-input samples, DIA methods on modern fast-scanning instruments employ increasingly narrow isolation windows with short injection times to minimize chimeric spectra that can hamper identification.^28,29^ However, as single-cell samples typically contain only 20–250 pg of protein, spectra are expected to contain fewer co-eluting ions, making chimeric spectra less prevalent.^5,30–32^ Dedicated acquisition strategies have therefore been developed to maximize ion accumulation at ultra-low input.^5,33^ Wide isolation window high-resolution MS1-DIA (WISH-DIA) combines wide isolation windows and long injection times with high-resolution MS1-based quantification and MS2-based precursor identification, increasing proteome coverage while maintaining sufficient points per peak.^5,6^

Beyond acquisition, sample preparation remains a major source of peptide losses, and nanolitre-scale processing offers potential to further increase sensitivity.^12–15^ At these volumes, sample evaporation becomes a challenge and requires dedicated workflow designs. Droplets have been digested at elevated temperatures under oil,^34^ in enclosed humidity chambers on microfabricated chips,^12,13^ with continuous rehydration^8,9^ or at the dew point.^10^ However, current nanolitre-scale label-free workflows are difficult to scale. Continuous rehydration is limited by the dispensing rates of current liquid handling platforms,^8,9^ and microfabricated chips such as the proteoCHIP EVO 96 restrict processing to 96 samples per chip and 192 per workflow.^8,9^ Digestion at the dew point on glass slides mitigates these shortcomings. High trypsin concentrations enable efficient digestion at the dew point without rehydration, and subsequent transfer to well plates combines nanolitre-scale processing with the throughput of standard plate formats.^10^ Yet, this approach was originally developed for multiplexed analysis and includes pooling and drying steps that are not required for label-free DIA. To the best of our knowledge, no such workflow has yet been fully optimized for label-free DIA, and the effects of master mix composition, including additives such as n-dodecyl-β-D-maltoside (DDM) or 2,2,2-trifluoroethanol (TFE), on digestion efficiency and peptide recovery at the dew point have not been systematically benchmarked.

Here, we present scTAP (single-cell TFE-Aided Proteomics), a streamlined, scalable one-pot workflow for label-free scp-MS at nanolitre volumes. Like nPOP,^10^ scTAP combines the cellenONE platform for master mix dispensing and cell isolation with hydrophobic glass slides and digestion at the dew point. By benchmarking master mix compositions, we show that small processing volumes and TFE improve peptide recovery from hydrophobic surfaces, and we define the trypsin concentrations and absolute amounts required for efficient digestion at the dew point. With the best-performing master mix composition at a processing volume of 15 nL, scTAP identified on average 4,649 protein groups per single HEK293F cell at 145 samples per day (SPD) on the Orbitrap Astral Zoom using DIA-NN 2.5. Compared with an established plate-based workflow, scTAP increased protein group identifications per cell by 17% and in combination with WISH-DIA, we further evaluated acquisition throughputs of up to 200 SPD. Finally, we apply scTAP to a primary glioblastoma patient sample and resolve tumour and immune cell types from the tumour microenvironment (TME) without prior antibody-based enrichment.

## Results

### Reduced volume and TFE enhance recovery of hydrophobic peptides

We first investigated how processing volume and TFE affect the recovery of peptides from hydrophobic surfaces. To this end, we used the cellenONE platform (Cellenion) to dispense droplets of 15-1,000 nL containing 100 pg of Pierce HeLa digest (pH 8.5) onto a fluorocarbon-coated glass slide (sciCHIP H1, Scienion). Dispensing and incubation were performed at 75% rel. humidity with dew-point-chase mode activated. Droplets were incubated for 4 h at ∼18-21 °C, then acidified, transferred automatically to an Eppendorf LoBind 384WP and measured on an Orbitrap Astral mass spectrometer (Fig. 1a). Precursor identifications declined with increasing processing volume by 31%, from an average of 10,261 at 15 nL to 7,093 at 1,000 nL (Fig. 1b). Inclusion of 20% TFE increased precursor identifications by an average of 12% across all volumes. We then investigated how volume and TFE influence the composition of identified precursors based on their GRAVY scores.^35^ Specifically, we compared 15 nL with 1,000 nL samples without TFE (effect of volume) and 15 nL samples with versus without TFE (effect of TFE). Identifications gained through smaller processing volumes or TFE addition were evenly distributed across the GRAVY score range (Fig. S1a-d). However, in both comparisons, precursors that were significantly more abundant (p < 0.05) were shifted towards higher GRAVY scores, with a median shift of 0.363 for TFE (p < 0.001) and 0.252 for 15 nL (p < 0.001), indicating preferential recovery of hydrophobic peptides (Fig. 1c).

**Figure 1:**
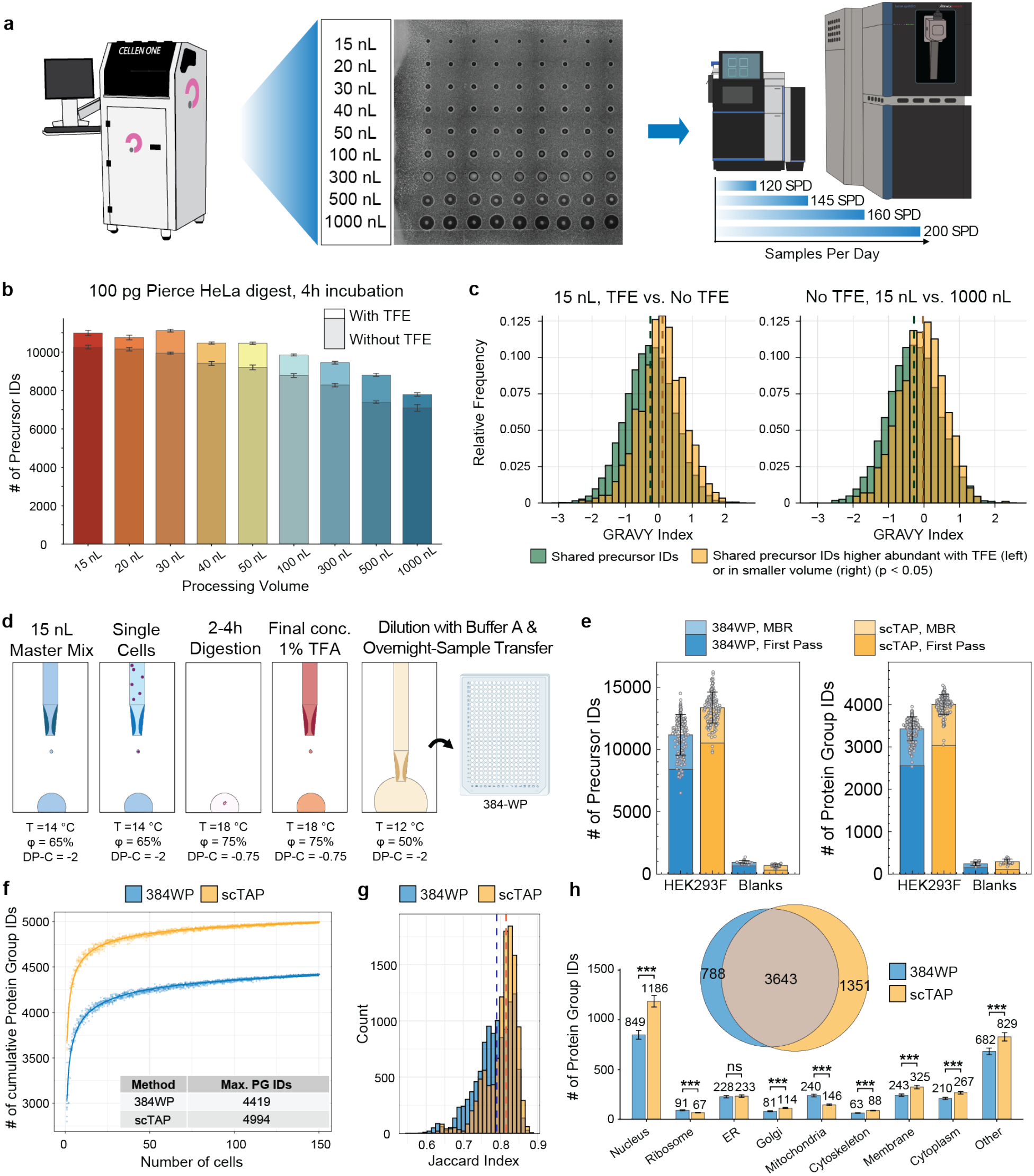
scTAP enables nanolitre-based label-free single-cell proteomics by mass spectrometry. **(a)** The cellenONE allows accurate dispensing of 15-1,000 nL droplets under temperature- and humidity-controlled conditions. Samples are automatically transferred to a 384WP, followed by liquid chromatography-mass spectrometry acquisition. **(b)** Mean number of precursor identifications from 100 pg Pierce HeLa digest droplets at varying volumes with and without 20% 2,2,2-trifluoroethanol (TFE), incubated for 4 h on a hydrophobic glass slide (n = 5 per condition; error bars, s.d.). **(c)** GRAVY index histograms of all quantified precursors and of precursors with higher abundance in either condition (p < 0.05, unadjusted Welch’s t-test, n = 5): with vs without TFE at 15 nL **(left)**, and 15 nL vs 1,000 nL without TFE **(right)**. **(d)** Overview of the scTAP workflow. **(e)** Mean number of precursor **(left)** and protein group **(right)** identifications per single HEK293F cell processed with the 384-well plate (384WP) workflow and scTAP (n = 150; error bars, s.d.) with and without match between runs (MBR). **(f)** Cumulative proteome coverage as a function of the number of randomly sampled cells (10 iterations per sample size) and **(g)** distribution of pairwise Jaccard indices, comparing the 384WP workflow with scTAP (n = 150 HEK293F cells each). Dashed lines indicate the median. **(h)** Euler diagram of protein groups identified with both workflows and mean number of protein groups per subcellular location (gene ontology cellular component; n = 150, error bars, 95% CI).

### scTAP enables sensitive nanolitre-scale single-cell proteomics on glass slides

Based on these findings, we developed scTAP, a streamlined, end-to-end, nanolitre-scale and slide-based workflow for label-free scp-MS on the cellenONE platform. The workflow starts with a single 15 nL master mix (2 ng Trypsin Platinum, 100 mM TEAB, 20% TFE) dispensing step at elevated humidity (65% rel. humidity, slide at ∼14-16 °C) onto a dew-point-cooled hydrophobic glass slide (Fig. 1d). Per slide up to 374 single cells are isolated into the droplets based on user-defined criteria and digested for 2-4 h on the slide, which is held at its dew point (∼18-21 °C at 75% rel. humidity). Digestion is stopped by adding trifluoroacetic acid (TFA) to a final concentration of 1%, after which each droplet is sequentially diluted overnight to 2.5 µL with buffer A and automatically transferred to an Eppendorf LoBind 384WP. Samples are then ready for liquid-chromatography MS (LC-MS) acquisition the next day.

We next compared TFE with the widely used surfactant DDM in terms of proteome coverage and dispensing performance. Using our 145 SPD acquisition method on the Orbitrap Astral Zoom and raw data processing with DIA-NN 2.5, we identified on average 3,815 and 4,477 protein groups from 17,194 and 22,223 precursors with 20% TFE and 0.1% DDM, respectively (Fig. S1e,f). Adding TFE to the DDM-containing master mix further increased identifications to 4,649 protein groups from 23,796 precursors. We also evaluated dispensing performance using type 2-coated piezo dispensing capillaries (PDC, Scienion) used in the cellenONE. In our hands, the TFE-only master mix dispensed most reliably, whereas DDM frequently caused dispensing inconsistencies, with the DDM-TFE mix behaving similarly to DDM alone. While at larger volumes a cell may still land in an off-target master mix droplet, precise dispensing of 15 nL droplets is critical for cell isolation at this scale. We therefore observed a trade-off between higher coverage with DDM or DDM-TFE and more consistent dispensing with TFE alone, which may be decisive for fully automated workflows using piezoelectric dispensing platforms such as the cellenONE.

We then benchmarked scTAP against our established in-house 384WP workflow.^5,6^ scTAP yielded 20% more precursor (p = 1.4E-30; two-sided Welch’s t-test) and 17% more protein group identifications per cell (p = 8E-54; two-sided Welch’s t-test; Fig. 1e). We next assessed how the number of single cells influences the cumulative number of identified protein groups (Fig. 1f).^36^ For each workflow, we randomly sampled 1-150 single cells, with 10 iterations per sample size, to estimate the cumulative proteome coverage. At 150 cells, cumulative coverage reached 4,419 and 4,994 protein groups for the 384WP workflow and scTAP, respectively. Notably, scTAP reached the maximum 384WP coverage with only ∼5 randomly selected cells on average. In addition, cells prepared using scTAP showed more consistent protein identifications than those prepared with the 384WP workflow, with a higher median Jaccard index (0.816 versus 0.790) and a narrower distribution (Fig. 1g). Finally, we compared the subcellular localization of identified proteins based on cellular component gene ontology (GO) terms (Fig. 1h). Of the 5,782 protein groups identified across both workflows, 1,351 and 788 were identified exclusively with scTAP and the 384WP workflow, respectively. scTAP identified significantly more nuclear, membrane, cytoskeletal, Golgi, and cytoplasmic proteins, whereas the 384WP workflow yielded more mitochondrial and ribosomal proteins. Although the harsher freeze-heat-thaw lysis of the 384WP workflow may aid recovery of proteins less accessible to proteases (e.g., mitochondrial and ribosomal proteins),^37,38^ scTAP improved coverage across most cellular compartments, most notably the nucleus, with an average increase of 40% in nuclear protein groups per single cell.

### Effect of trypsin concentration, trypsin amount, and processing volume on proteome depth

In sub-µL scp-MS workflows, sample evaporation can lead to incomplete or failed digestion and thus reduced proteome coverage. Previous workflows have addressed this either by digesting at elevated temperatures with various evaporation-mitigation strategies,^12,13,20^ or at room temperature under dew point control with high protease concentrations^10^. Here, we investigated how trypsin concentration, trypsin amount and processing volume affect proteome coverage under dew-point-controlled conditions. Using scTAP, we digested single HEK293F cells in 10-1,000 nL of master mix at varying trypsin concentrations and amounts, keeping one parameter constant in each experiment.

First, we varied the volume (15-1,000 nL) at a constant trypsin amount of 2 ng per droplet (Fig. 2a). As the volume increased, and the trypsin concentration concomitantly decreased (133 to 2 ng/µL), identifications declined steadily from an average of 3,982 to 479 protein groups, in line with our initial findings (Fig. 1b). Keeping the volume constant at 15 nL while lowering the trypsin concentration (133 to 2 ng/µL), and thus the amount (2 to 0.03 ng), produced a similar decline from 3,669 to 70 protein groups (Fig. 2b), with identifications dropping by 89% between 0.3 and 0.1 ng trypsin per droplet. In both experiments, as expected, this decline was accompanied by increasing missed-cleavage rates (from 12% to 30% and from 10% to 25%, respectively), indicating reduced digestion efficiency at lower trypsin concentrations and amounts. Next, we held the trypsin concentration constant at 20 or 133 ng/µL while varying the processing volume, and thus the absolute trypsin amount. At 133 ng/µL, with trypsin amounts of 1.3-13.3 ng (10 to 100 nL), identifications changed only slightly, peaking at 3,739 protein groups at 4 ng (30 nL) and declining moderately to 3,339 at 13.3 ng (100 nL; Fig. 2d). At 20 ng/µL, by contrast, with trypsin amounts of 0.2-10 ng (10 to 500 nL), identifications rose steadily from 1,554 at 0.2 ng (10 nL) to 2,880 protein groups at 2 ng (100 nL), and then more gradually to 3,361 at 10 ng (500 nL; Fig. 2c). This increase was accompanied by a decrease in missed cleavages from 24% to 18%, suggesting that higher trypsin amounts compensate for reduced enzymatic activity at the dew point and may additionally reduce adsorptive peptide losses.

**Figure 2:**
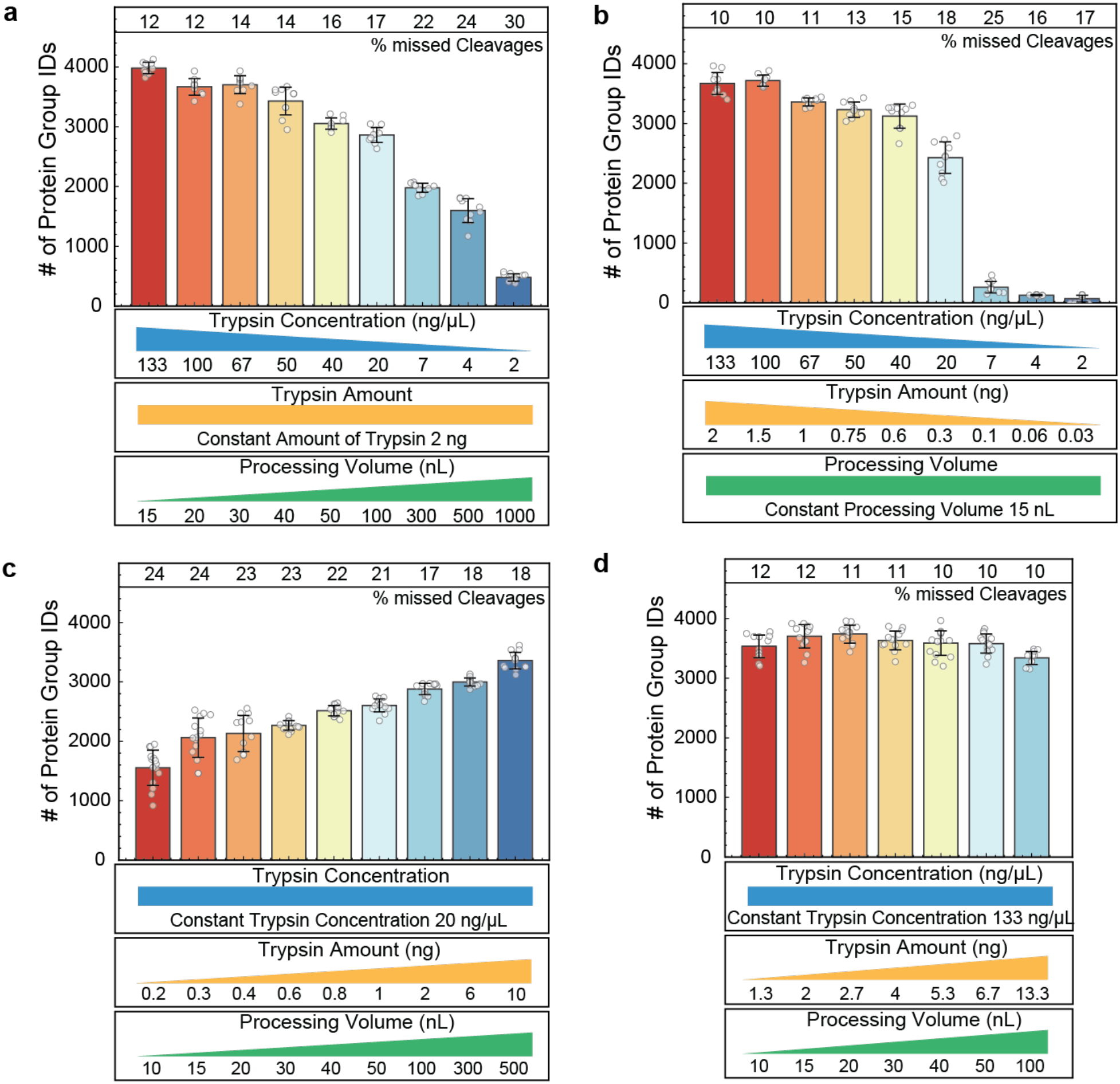
Trypsin concentration and amount determine proteome depth during room temperature digestion in sub-µL volumes. Mean number of protein group identifications per single HEK293F cell at constant **(a)** 2 ng trypsin, **(b)** 15 nL processing volume, **(c)** 20 ng/µL or **(d)** 133 ng/µL trypsin concentration (n = 10 in (a,b); n = 12 in (c,d); error bars, s.d.). Top panels show the percentage of missed cleavages per condition. Bottom panels show the master mix composition (trypsin concentration, trypsin amount and processing volume) per condition.

### 120 to 200 SPD WISH-DIA methods maintain proteome depth and quantitative accuracy at ultra-low input amounts

Throughput in label-free scp-MS is currently limited mainly by chromatographic separation, so short gradients are essential for applications that require hundreds or thousands of single cells to be analysed. We therefore evaluated four LC-MS methods based on WISH-DIA,^5^ using a trap-and-elute setup (IonOpticks Aurora™ Elite 8 cm × 75 µm analytical column combined with a PepMap™ Neo trap cartridge) on the Vanquish Neo coupled to the Orbitrap Astral mass spectrometer. Single HEK293F cells were acquired at 120, 145, 160, and 200 SPD with active gradient lengths of 8.5, 6.1, 5.2, and 3.0 min, respectively (Fig. 3a), and then analysed with DIA-NN 2.5 and Spectronaut 20.4. With DIA-NN, we identified on average 3,579, 3,810, 3,456, and 3,062 protein groups per single cell from 11,250, 12,265, 10,665, and 8,712 precursors at 120, 145, 160, and 200 SPD (Fig. 3b). With Spectronaut, we identified 3,348, 3,684, 3,629, and 3,123 protein groups from 13,819, 15,328, 14,369, and 10,992 precursors. Although Spectronaut identified ∼27% more precursors across all methods, both search engines performed similarly at the protein level.

**Figure 3:**
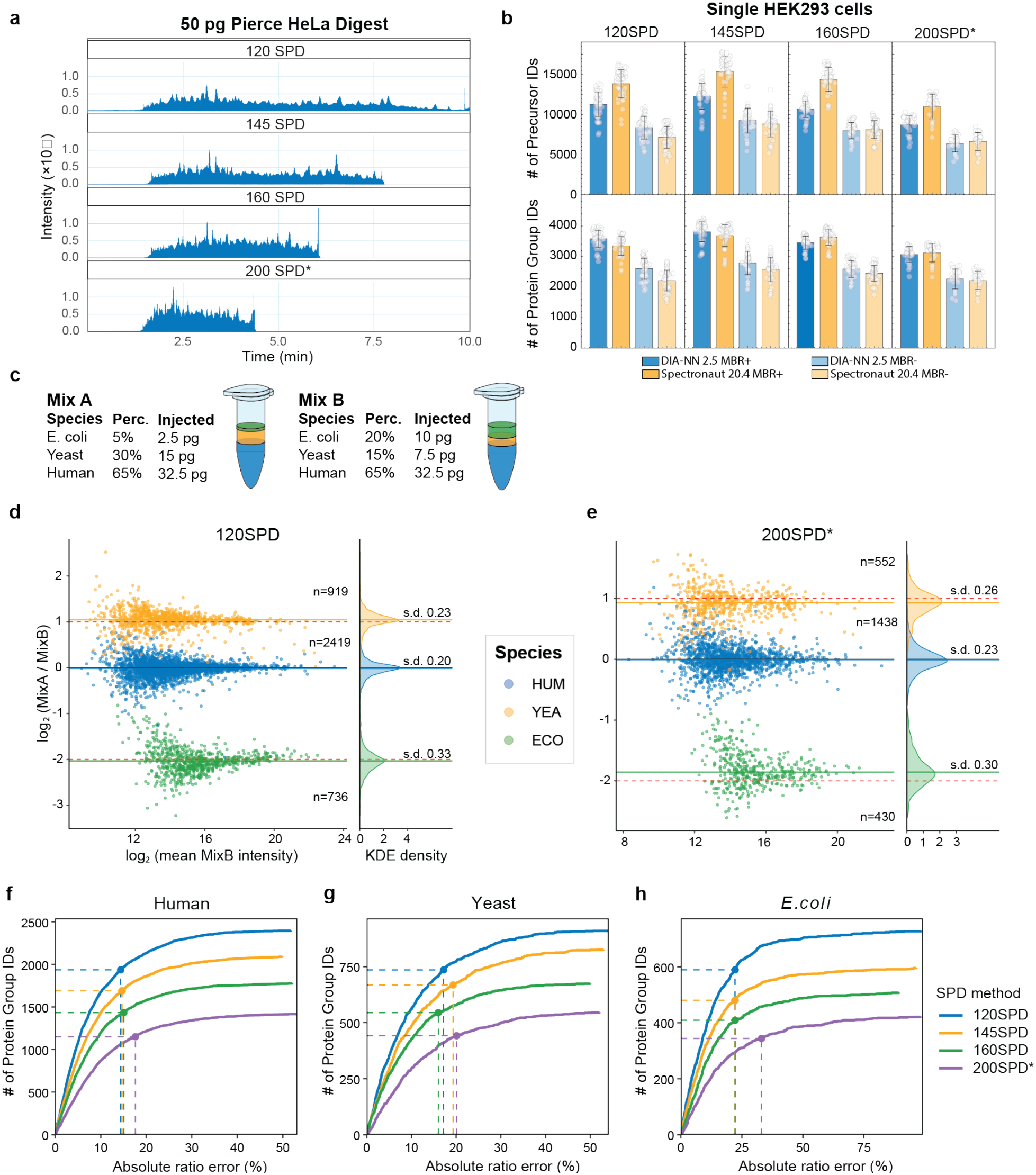
High-throughput WISH-DIA^5^ methods maintain proteome depth and quantitative accuracy at ultra-low input levels. **(a)** Representative total ion current (TIC) chromatograms of 50 pg Pierce HeLa digest injections acquired with 120, 145, 160 and 200* SPD WISH-DIA methods on an Orbitrap Astral mass spectrometer. **(b)** Number of precursor **(top)** and protein group **(bottom)** identifications per single HEK293F cell, analysed with DIA-NN 2.5 and Spectronaut 20.4 with and without match between runs (MBR, n = 45; error bars, s.d.). Spectronaut searches without MBR were performed in method evaluation mode. **(c)** Composition of the mixed-species samples Mix A and Mix B, containing human, yeast and *E. coli* peptides. **(d,e)** Log2 protein group fold changes (Mix A/Mix B) plotted against log2 mean protein intensity in Mix B **(left)**, and kernel density estimates (KDE) of the fold changes **(right)**, for the **(d)** 120 SPD and **(e)** 200* SPD methods. Dashed lines indicate theoretical ratios. Proteins were filtered for ≥60% completeness across replicates per protein mix type. **(f-h)** Number of protein group identifications plotted against absolute percentage ratio error for **(f)** human, **(g)** yeast, and **(h)** *E. coli* protein groups. Dashed lines indicate the ratio error below which 80% of protein groups fall. **\*** At 3 min active gradient length, throughput becomes limited by the autosampler wash rather than separation time. 200 SPD thus only reflects the theoretical throughput, once the autosampler wash speed is increased, according to 160 SPD overhead time.

We next assessed the accuracy and precision of the methods using 50 pg injections of two HYEdra (Protec #SmixDAB_1) mixed-species samples containing different ratios of human (H), yeast (Y) and *E. coli* (E) peptides (Mix A: H:Y:E = 65:30:5; Mix B: H:Y:E = 65:15:20) (Fig. 3c).^3,11,39^ This corresponds to only 15 and 7.5 pg of yeast peptides, and 2.5 and 10 pg of *E. coli* peptides, in Mix A and Mix B, respectively. The standard deviations of the measured log2 ratios ranged from 0.20 to 0.33 across all throughputs and species (Fig. 3d,e and Fig. S2a-d), indicating precision comparable to that of recent mixed-species benchmarks on the Orbitrap Astral despite five-fold lower input.^3,11^ Median log2 ratios deviated by less than 0.072 from the theoretical ratios for human (0) and yeast (+1) proteins. *E. coli* protein ratios (-2) at higher throughputs were slightly compressed towards 0, with median log2 ratios deviating by 0.111 (160 SPD) to 0.145 (200 SPD). To assess measurement accuracy and depth, we ranked the protein group identifications by their ratio errors relative to the expected values (Fig. 3f-h). With increasing throughput, identifications decreased from 2,419 to 1,438 human, 919 to 552 yeast, and 736 to 430 *E. coli* protein groups from 120 to 200 SPD. Notably, across all throughputs, 80% of the identified human, yeast, and *E. coli* protein groups showed ratio errors below 18%, 21%, and 34%, respectively. The higher ratio errors for *E. coli* likely reflect its low input in Mix A (2.5 pg), which places many proteins closer to the limit of detection. At 145 SPD, 80% of protein groups across all species showed ratio errors below 23%, comparable to the 120 SPD method. As the 145 SPD method, used throughout this study, also provided the highest single-cell proteome depth (Fig. 3b), in our setup, it offers the best balance between depth, quantitative performance and throughput.

### scTAP resolves cell types of the primary glioblastoma tumour microenvironment

Beyond cultured cell lines, primary samples pose additional challenges for scp-MS. Proteome depth strongly depends on cell size, as protein content scales with cell volume.^1,3,6^ Primary cells, which are often smaller and metabolically less active than cultured cell lines, therefore typically yield fewer identifications and are particularly challenging to analyse.^6,40,41^ On the Orbitrap Astral, for example, primary CD34+ bone marrow cells yielded approximately 1,300 protein groups per cell, compared with around 3,500 for HEK293F cells.^6^ Deeper proteome coverage of primary cells is thus essential for resolving the cell types and states that underlie disease. To test the capabilities of scTAP in a complex primary sample using our 145 SPD acquisition method, we isolated single cells from a dissociated primary glioblastoma tumour without prior selection of cell types. The glioblastoma TME is a highly heterogeneous cellular landscape in which immune cells make up a substantial proportion of the cell population^42^ and thus provides a stringent test of both workflow sensitivity and data quality (Fig. 4a).

**Figure 4:**
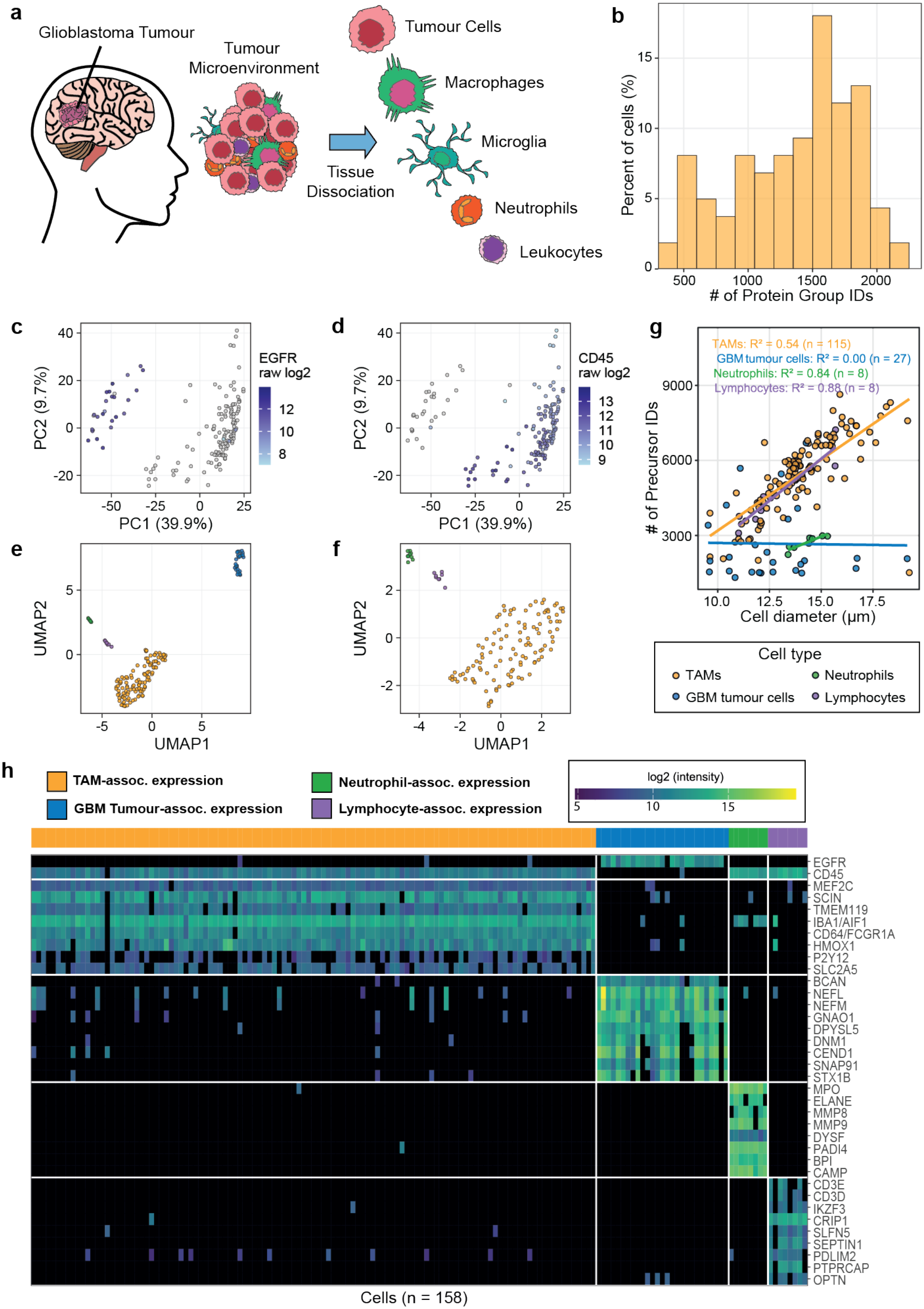
scTAP resolves cell types of the glioblastoma tumour microenvironment (TME). **(a)** Schematic of cell populations present in a glioblastoma TME. **(b)** Distribution of protein group identifications per cell across all filtered cells (n = 158). **(c,d)** Principal component analysis (PCA) of single cells from a primary glioblastoma TME (n = 158), coloured by **(c)** EGFR or **(d)** CD45 abundance (log2 raw intensity) or no expression of EGFR or CD45 (grey dots). **(e,f)** Uniform manifold approximation and projection (UMAP) of **(e)** all cells and **(f)** CD45-positive cells only. **(g)** Number of precursor identifications plotted against cell diameter, coloured by cell type (tumour-associated macrophages/microglia (TAMs), glioblastoma (GBM) tumour cells, neutrophils and lymphocytes), annotated based on marker protein abundance (n = 158). Lines indicate linear regression fits with corresponding R² values. **(h)** Heatmap of selected cluster-specific marker proteins (log2 MaxLFQ intensity; black, not identified) across single cells grouped by cluster.

After tumour dissociation, cells were isolated with the cellenONE, processed using scTAP, and measured on the Orbitrap Astral at 145 SPD. As expected, analysis depth varied widely across cells, with on average 1,370 protein groups from 4,736 precursors and up to 2,188 protein groups from 8,638 precursors (DIA-NN 2.5 with match between runs (MBR); Fig. 4b, Fig. S3a-c). Principal component analysis (PCA) of cells with at least 400 protein groups identified revealed two distinct clusters, corresponding to EGFR-expressing tumour cells and CD45-expressing immune cells (Fig. 4c,d). Subsequent uniform manifold approximation and projection (UMAP) further resolved three distinct immune cell clusters in addition to the tumour cell cluster (Fig. 4e,f). Known marker proteins identified these clusters as glioblastoma tumour cells (e.g., EGFR, BCAN, DPYSL5), tumour-associated macrophages/microglia (TAMs; e.g., MEF2C, SCIN, TMEM119, IBA1/AIF1), neutrophils (e.g., MPO, ELANE, MMP8, MMP9) and lymphocytes (e.g., CD3E, CD3D, CRIP1, SLFN5) (Fig. 4h). Notably, glioblastoma tumour cells co-expressed EGFR with neuronal and synaptic proteins such as NEFL, NEFM and SNAP91, consistent with the neurodevelopmental origin and the heterogeneous, plastic cellular states described for glioblastoma.^43,44^ While our particular sample was taken from the tumour core, contributions from adherent neuronal material such as residual axons or synapses cannot be fully excluded.

After annotating cell types accordingly, we identified on average 1,564, 796, 917 and 1,322 protein groups from 5,465, 2,671, 2,714 and 4,569 precursors per TAM, glioblastoma tumour cell, neutrophil and lymphocyte, respectively (Fig. S4a,b). Across all cells, precursor identifications correlated only weakly with cell diameter (R² = 0.30; Fig. S4c). Within cell types, however, correlations were stronger for TAMs (R² = 0.54), neutrophils (R² = 0.84) and lymphocytes (R² = 0.88; Fig. 4g). By contrast, glioblastoma tumour cells showed no correlation between cell diameter and precursor identifications (R² < 0.01). This suggests that in malignant tumour cells, proteome depth may be governed by cellular state rather than cell size alone, although the isolation of cell-sized debris, or cells with reduced protein content due to leakage, which would not all be excluded by DAPI staining, cannot be fully ruled out.^45^ Together, these results demonstrate that scTAP is a sensitive, high-throughput workflow for resolving cell-type-specific proteomes in complex primary tissues.

## Discussion

Here, we present scTAP, a nanolitre-scale platform for label-free scp-MS on the cellenONE that combines TFE-aided peptide recovery with dew-point-controlled digestion and processes up to 374 single cells in parallel. At an acquisition throughput of 145 SPD, scTAP increased proteome coverage compared with our plate-based workflow and resolved cell types in a primary glioblastoma without prior antibody-based cell enrichment.

Besides trypsin and buffer, the scTAP master mix contains TFE as a recovery-enhancing additive, which can be combined with surfactants such as DDM. With a TFE-only master mix alone, scTAP identified 17% more protein groups than our 384WP workflow. Combining TFE with DDM further increased coverage to an average of 4,649 protein groups per single HEK293F cell (145 SPD WISH-DIA, Orbitrap Astral Zoom), exceeding either additive alone. Notably, at a 15 nL processing volume, even a DDM concentration of 0.1% in the master mix corresponds to only 15 ng of DDM per injection, below the 25-100 ng per run reported not to accumulate on the LC system.^46^ In our hands, DDM-containing master mixes dispensed less consistently than TFE alone, making TFE-only compositions preferable for future fully automated workflows based on the cellenONE platform. The small processing volume also limits the amount of trypsin introduced at the high concentrations needed for efficient digestion at ∼18 °C, thereby reducing background from trypsin autolysis peptides.

scTAP builds on nPOP, which established single-cell processing on hydrophobic glass slides and showed that high protease concentrations enable digestion at the dew point.^10^ Other strategies counteract evaporation during digestion at 37 °C by submerging droplets in oil^34^, continuously rehydrating them^8,9,47^, enclosing samples in humidity chambers^13,20,48^, or processing them in larger volumes^5,47^. However, depending on the approach, these strategies complicate sample retrieval, require manual handling, are prone to volume fluctuations, increase adsorptive losses (Fig. 1b), or are difficult to scale. Dew-point-controlled digestion avoids these limitations, so that processing throughput is currently limited mainly by the speed of sample transfer from the slide to the well plate and by autosampler capacity. Adding a second glass capillary to the cellenONE and enabling 1536-well plate support in the Vanquish Neo software would allow up to 1,122 single cells to be processed in a single sample preparation run for label-free DIA-based proteomics.

In contrast to nPOP, which lyses cells in DMSO before separately dispensing trypsin, scTAP combines lysis and digestion in a single 15 nL master mix dispensing step, omitting DMSO completely. Furthermore, nPOP was mainly developed for multiplexed analysis with isobaric^10^ or non-isobaric labels^25^. The generated samples are therefore pooled and transferred to a 384WP using 100% acetonitrile, which requires complete evaporation and thus risks additional adsorptive peptide losses, followed by resuspension in buffer A for LC-MS injection. By contrast, scTAP is tailored to label-free DIA and does not require labelling or pooling steps. Samples are digested within 2-4 h, then automatically diluted to 2.5 µL with buffer A and transferred to a 384WP overnight, so that up to 374 single-cell digests are ready for injection the next morning.

In our trypsin titration experiments, processing volume played only a secondary role compared with trypsin concentration and amount during digestion at the dew point, with missed-cleavage rates being inversely related to proteome coverage (Fig. 2a-d). By keeping the volume, trypsin concentration, or trypsin amount constant in turn, we identified minimum thresholds of 0.2-0.3 ng trypsin and approximately 20 ng/µL for sufficient digestion, and 2 ng at 133 ng/µL for optimal coverage. Interestingly, at a constant lower concentration of 20 ng/µL, increasing the trypsin amount improved both identifications and digestion efficiency despite the concurrent increase in volume. This likely reflects both a larger number of trypsin molecules compensating for reduced enzymatic activity at the dew point and excess trypsin and its autolysis products acting as a carrier that reduces adsorptive peptide losses.

Despite five-fold lower input (50 pg vs. 250 pg per injection), the WISH-DIA methods achieved quantitative performance in mixed-species benchmarks comparable to recent Orbitrap Astral studies at up to 200 SPD.^3,11^ At an active gradient length of 3 minutes (i.e., 200 SPD), throughput on the Vanquish Neo is currently limited by sample injection and the autosampler wash, which together takes 6 minutes, so that approximately half of the run-to-run time is not used for analytical separation. Dual-trap^49^ or dual-column^11,50^ setups could circumvent this limitation by performing sample loading and washing in parallel with analytical separation. Based on the performance of our fastest method, this could potentially increase throughput to 400 SPD, while maintaining proteome coverage of approximately 3,000 protein groups identified per single HEK293F cell with theoretically 12,000 cells measured per month. The choice of throughput involves a trade-off between proteome depth and quantitative accuracy. Shorter gradients reduced identifications and increased ratio errors, particularly for low-abundance proteins. As expected, this was most evident for *E. coli* proteins in our mixed-species benchmarks, which accounted for only 2.5 pg of the Mix A input. High-throughput methods such as 200 SPD are therefore best suited to applications that rely on robust cell type classification or the quantification of highly abundant proteins, whereas the detection of subtle quantitative differences in low-abundance proteins may require longer gradients. Moreover, mixed-species benchmarks assess quantitative performance only for defined ratios, and further benchmarking strategies will be needed to establish the reliability of high-throughput gradients for single-cell analyses.

Applied to the glioblastoma TME, scTAP resolved tumour cells, TAMs, neutrophils and lymphocytes based on their proteome profiles. Across the cell population, precursor identifications correlated only weakly with cell diameter (R² = 0.30; Fig. S4c). After cell type annotation, precursor identifications correlated considerably more strongly with cell diameter within each immune cell type (R² = 0.54-0.88), consistent with protein content scaling with cell size.^1,3,6^ By contrast, glioblastoma tumour cells showed no correlation (R² < 0.01). This may reflect the plasticity of glioblastoma tumour cells across distinct cellular states,^44^ whose proteome composition may vary more between cellular states than with cell size. Although DAPI staining excluded membrane-compromised cells, cell-sized tumour debris with reduced protein content cannot be fully ruled out.^45^ Together, these data indicate that proteome depth scales differently with cell size across cell types, likely due to differences in proteome composition and protein density. We therefore caution against excluding cells that deviate from a global regression between cell size and proteome depth in heterogeneous populations such as the glioblastoma TME, as this may selectively remove cells of interest.

In summary, scTAP minimizes surface losses and optimizes single-cell processing at the dew point, enabling sensitive, high-throughput and label-free scp-MS at the nanolitre scale.

## Materials and Methods

### HEK293F cell culture and cell sorting

HEK293F cells (Gibco^TM^, #R79007) were cultured at 37 °C and 5% CO_2_ in FreeStyle^TM^ FBS-free media containing 1% Pen-Strep (Gibco^TM^, #15140122). Cells were harvested at 80% confluency and washed twice with ice-cold PBS, then resuspended in PBS containing 5 µg/mL DAPI (Invitrogen^TM^, #D1306). Cells were incubated for 5 minutes at 4 °C, protected from light, and then washed a final time. For the workflow comparison, cells were harvested, washed twice with DPBS and for fixation resuspended with PBS containing 2% (v/v) formaldehyde according to Piga et al. fixation protocol.^51^ Cells were incubated for 10 minutes at 4 °C and then washed a final time and diluted to 200-300 cells/µL. The cellenONE® X1 was used for cell sorting (Cellenion^TM^). HEK293F cells were isolated based on pre-defined isolation criteria and gated for cell diameter 19-23 µm and a maximum elongation of 1.75. For DAPI-stained cells, blue fluorescence detection was activated.

### Primary glioblastoma preparation and cell sorting

A fresh surgically resected primary glioblastoma patient specimen was obtained from the Department of Neurosurgery, Rigshospitalet, Copenhagen University Hospital, Copenhagen, Denmark (see Ethics section). The whole tumour specimen was cut into smaller pieces and tumour core pieces were transferred to C-tubes (Miltenyi Biotec, #130-093-237) containing the buffer and enzyme cocktail provided in the Brain Tumor Dissociation Kit (P) (Miltenyi Biotec, #130-095-942). The C-tubes were placed carefully on the gentleMACS™ Dissociator, #130-093-235, and were subjected to the protocol 37C_BTDK_1 provided by Miltenyi Biotec. After the initial run, due to the presence of visible clumps, a quick h_tumor_02 protocol, provided by Miltenyi Biotec, was run 1-2 times to dissociate the clumps. Enzymatically digested and mechanically dissociated tissue was transferred to a 50 ml tube through a 70-μm strainer (Miltenyi, #130-098-463). The filtered suspension was centrifuged at 300 x g for 4 minutes at room temperature (RT). Red blood cells were lysed using red blood cell lysis buffer (Santa Cruz, #SC296258) and additional debris was removed using debris removal solution (Miltenyi Biotec, #130-109-398) and a density gradient, according to the manufacturer’s protocols.

Cells were washed twice with ice-cold DPBS, then resuspended in DPBS containing 5 µg/mL DAPI (Invitrogen^TM^, #D1306). Cells were incubated for 5 minutes at 4 °C, protected from light, and then washed a final time. Cells were sorted using the cellenONE® X1 based on pre-defined isolation criteria and gated for cell diameter 9.5-20 µm and a maximum elongation of 10. Blue fluorescence detection was activated.

### scTAP sample preparation

10-1,000 nL of master mix (2-133 ng/µL Trypsin Platinum (Promega^TM^, #VA9000), 100 mM triethylammonium bicarbonate buffer at pH 8.5 (TEAB; Sigma-Aldrich^TM^ #T7408) and 20% (v/v) 2,2,2-trifluoroethanol (TFE, Sigma-Aldrich^TM^, #T63002)) was dispensed on a dew-point-cooled (dew point correction value -2.0) sciCHIP H1-coated glass slide (Scienion, #CSC-5325-25) at rel. humidity 65%. For all cellenONE dispensing steps, a type 2-coated piezo dispensing capillary (PDC, Scienion, #S00028) was used. Cells were then isolated into the master mix droplets and incubated for 2-4 h at the dew point (corr.-value -0.75) and 75% rel. humidity. To stop the digestion, 10% trifluoroacetic acid (TFA) was added to achieve a final concentration of 1% in each droplet. Each droplet was then automatically diluted with 0.1% formic acid (FA) to achieve a final volume of 2.5 µL and then transferred to a low-binding Eppendorf LoBind PCR 384-well plate (384WP, Eppendorf #0030129547) in sequential order overnight at the dew point (corr.-value -2.0) and at rel. humidity 50%. The next day, samples were directly placed in the LC autosampler or stored at -80 °C until measurement. To minimize cross-contamination, PDCs were thoroughly cleaned using a sequential wash protocol, applying two SciClean tasks, first with 70% isopropanol and then with 50% acetonitrile in 0.1% FA before master mix dispensing and after cell isolation. Alternatively, only PDCs that were never used for cell isolation or sample transfer were attached for master mix dispensing, thereby eliminating the risk of cross-contamination.

### 384WP sample preparation

The 384WP sample preparation workflow was based on recent works from our laboratory for FACS and was adapted for cell isolation on the cellenONE® X1.^5,6^ In short, 1 µL of lysis buffer (100 mM TEAB buffer at pH 8.5 (Sigma-Aldrich^TM^ #T7408) and 20% (v/v) TFE (Sigma-Aldrich^TM^ #T63002)) was pre-dispensed into a low-binding Eppendorf LoBind PCR 384WP (Eppendorf #0030129547) according to our previous 384WP-based workflows.^5,6^ For all cell-isolation processes the cellenONE® X1 was used (Cellenion^TM^). Cells were isolated into lysis buffer, then frozen on dry ice for 10 minutes. Samples then were heated at 95 °C for 5 minutes in a PCR-cycler. 1 µL of digestion buffer (2 ng Trypsin Platinum (Promega^TM^ #VA9000), 100 mM TEAB) was added to the lysates. Digestion was carried out at 37 °C overnight and subsequently stopped with 1 µL 1% TFA. For all 384WP reagent dispensing steps the I-DOT One (Dispendix) was used.

### Mixed Species injections

For all mixed species injections HYEdra (Protec #SmixDAB_1) reference digests were initially resuspended to 50 ng/µL in 2% ACN, 0.05% DDM in 0.1% TFA and stored at -80 °C. Aliquots were further diluted to a final concentration of 1 ng/µL using 0.1% FA, ready for injection.

### LC-MS acquisition

Samples were measured on an Orbitrap™ Astral or Orbitrap™ Astral Zoom mass spectrometer operated in positive mode with the FAIMS Pro interface at a compensation Voltage -48 V in combination with a reversed phase Vanquish™ Neo UHPLC system (Thermo Fisher Scientific™). If not indicated otherwise, the Orbitrap™ Astral was used for measurement. Peptides were separated on the integrated emitter column IonOpticks Aurora™ Elite (8 cm × 75 µm, 1.7 µm particle size and 120 Å pore size, Gen 3 and Gen 4) in combination with a PepMap™ Neo trap cartridge (5 mm × 300 µm, 5 µm particle size and 100 Å pore size). All separations were carried out with the column oven set to 50 °C. Mobile phases A and B were 0.1% FA in water and 0.1% FA in acetonitrile. Different chromatographic gradients and data-independent acquisition (DIA) methods were used and are summarized in Supplementary Data 1.

### MS Raw Data Analysis

All raw files were processed with DIA-NN^21^ 2.5 (library-free mode with an in silico predicted spectral library) and Spectronaut^22^ 20.4 (directDIA+), using the reviewed human proteome (UniProt UP000005640, downloaded on 15^th^ June 2023). If not indicated otherwise, DIA-NN 2.5 was used for raw data processing. For mixed-species samples, reference proteomes of yeast (UP000002311), *E. coli* (UP000000625), and human (UP000005640) were downloaded on 2nd July 2025. The digestion enzyme was set to Trypsin/P, with up to two missed cleavages. Protein N-terminal acetylation and methionine oxidation were set as variable modifications, and cysteine carbamidomethylation as a fixed modification. As single cells were not reduced and alkylated, carbamidomethylation was not set for single-cell experiments. For all benchmarking experiments, match between runs (MBR) was restricted to runs of the same condition, without matching across workflows, master mix compositions or volumes. To disable MBR in Spectronaut, method evaluation mode was enabled, and each run was assigned its own condition. Gliablastoma TME data were searched with MBR enabled.

### Data analysis

Exported Spectronaut and DIA-NN reports were analysed in R (v4.5) using custom scripts. Precursors and protein groups were filtered at 1% FDR. For all benchmarking experiments, samples below and above 1.5 x IQR (Q1 - 1.5 x IQR; Q3 + 1.5 IQR) of precursor and protein group identifications within each condition were marked as outliers and excluded from comparisons.

The GRAVY index of each peptide was calculated as the mean Kyte-Doolittle hydropathy value of its amino acids, using the stripped peptide sequence.^35^ Differential abundance between conditions was assessed per precursor by Welch’s t-test on log2-transformed intensities (precursors with at least 3 of 5 valid values per condition; unadjusted p < 0.05), and GRAVY distributions of significantly more abundant precursors were compared with all other precursors by a two-sided Wilcoxon rank-sum test.

Glioblastoma TME data was first filtered based on DIA-NN FDR recommendations (Lib.PG.Q.Value ≤ 0.01, Lib.Q.Value ≤ 0.01, Q.Value ≤ 0.01 and PG.Q.Value ≤ 0.05).^52^ Then cRAP proteins were removed and protein groups were filtered based on 15% data completeness. Single cells were filtered for at least 400 protein group identifications. For principal component analysis (PCA) and UMAP, missing values were imputed by random forest imputation (missForest)^53^ on the filtered dataset. Imputed data were used for visualization and clustering only. UMAP embeddings were computed with R package uwot using Euclidean distance, n_neighbors = 15, min_dist = 0.1, two output dimensions and random seed 123. Clusters were annotated as tumour-associated macrophages/microglia, glioblastoma tumour cells, neutrophils and lymphocytes based on a curated panel of marker proteins and on cluster-exclusive proteins.

## Author Contributions

D.H., V.P., and E.M.S. designed the study. D.H., K.S., A.H., M.W.N. and A.A. performed the experiments. K.S. and B.W.K. assessed the adequacy of patient tissue. D.H. and P.A.F. performed the data analysis. The manuscript was drafted by D.H. and revised by K.S., J.W., B.F., B.W.K, V.P. and E.M.S., and has been read and approved by all authors. V.P. and E.M.S. supervised the work.

## Acknowledgements

This work was funded by the following grants to E.M.S.: 1) reference number NNF21OC0071016 from the Novo Nordisk Foundation, 2) case no. 2067-00053B from the Independent Research Fund Denmark, 3) Lundbeck Foundation case no. R413-2022-869, and 4) the DigitSTEM initiative with Bioneer. B.F. is the recipient of a fellowship from the Novo Nordisk Foundation as part of the Copenhagen Bioscience PhD Programme, supported through grant NNF19SA0035442. This project has received funding from the European Union’s Horizon 2020 research and innovation programme under the Marie Sklodowska Curie grant agreement No. 101034291 (DISCOVER). This work was also funded by a Villum Fonden grant to V.P. (741-00070216). We are grateful to Luisa Marie Schmidt for critical reading of the manuscript and for kindly providing illustrations of the Vanquish Neo and Orbitrap Astral. The authors thank the neurosurgery and neuropathology teams at Rigshospitalet Copenhagen for providing the surgical tissue samples used in this study. The authors also thank the Kristensen group members, especially Matilde Righetti, Sara Artzi, Hannah Rostalski, and Maria Ruvio, for helping with coordination with the hospital.

## Ethics statement

This study was approved by the Regional Committee on Health Research Ethics for the Capital Region of Denmark (Project ID H-200027055) and the Danish Data Protection Agency (file number: P-2020-695).

## Supplementary Figures

**Figure S1:**
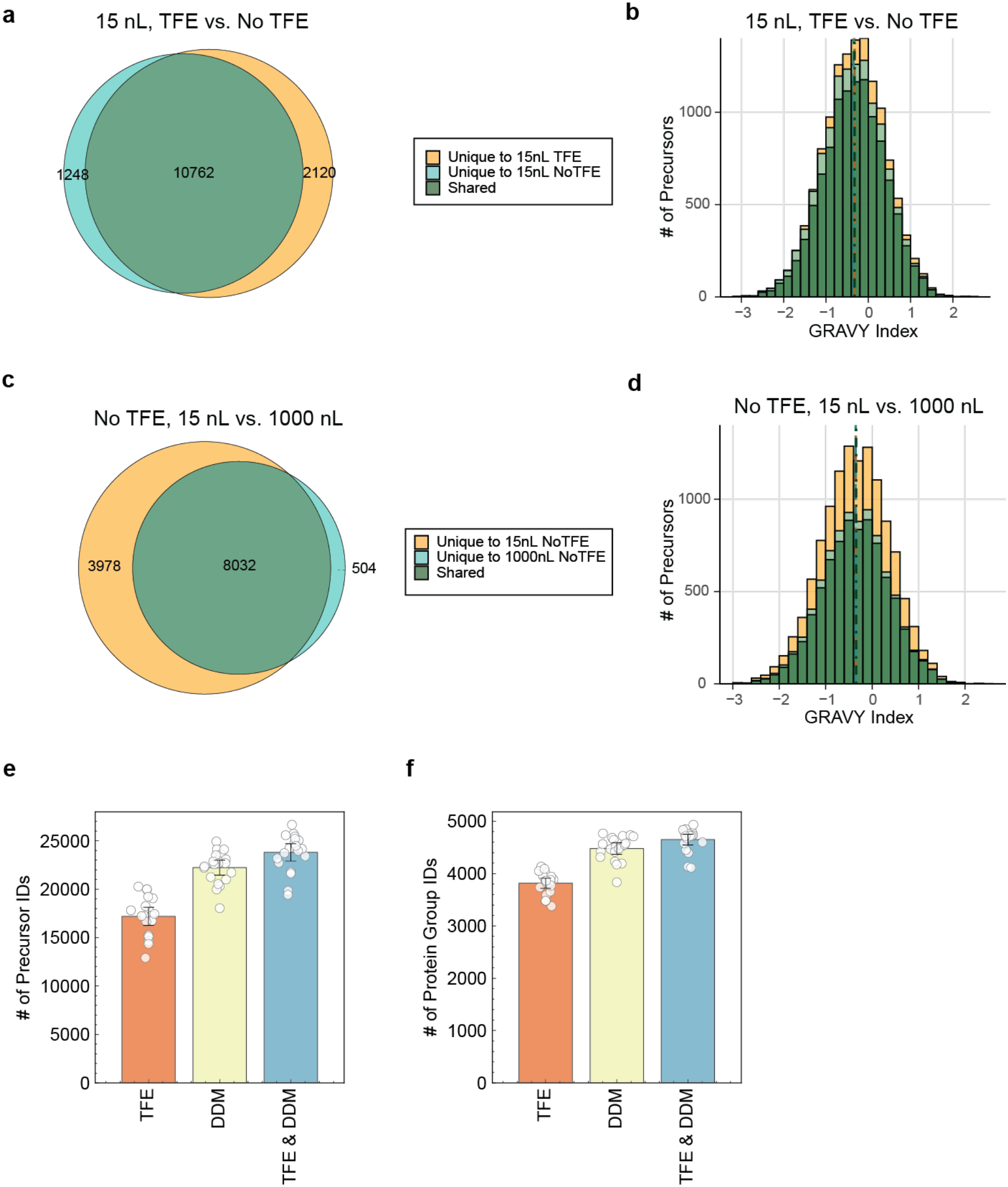
Identification gains from smaller volumes and 2,2,2-trifluoroethanol (TFE) are evenly distributed across the GRAVY score range, and TFE and DDM combined outperform either additive alone. **(a-d)** 100 pg Pierce HeLa digest droplets at varying volumes with and without 20% TFE, incubated for 4 h on a hydrophobic glass slide (n = 5 per condition). **(a)** Euler diagram and **(b)** GRAVY score histogram of precursors identified at 15 nL with and without TFE. **(c)** Euler diagram and **(d)** GRAVY score histogram of precursors identified at 15 nL and 1,000 nL without TFE. **(e,f)** Mean number of **(e)** precursor and **(f)** protein group identifications per single HEK293F cell digested in a master mix containing TFE, DDM, or a combination of TFE and DDM (n = 20; error bars, s.d.).

**Figure S2:**
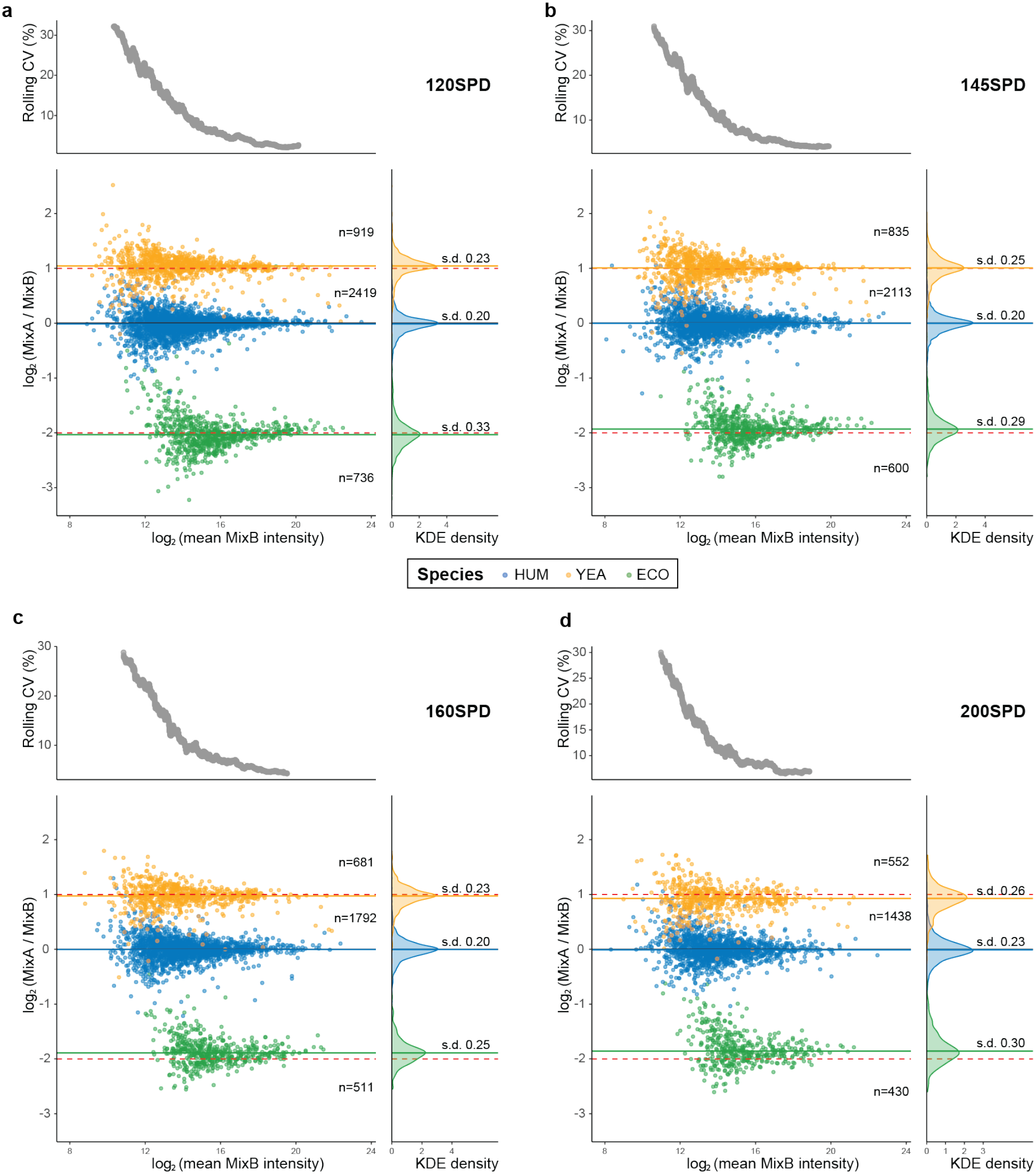
Quantitative precision and accuracy across all four WISH-DIA methods. **(a-d)** Coefficient of variation (CV) distributions of protein group intensities for human, yeast and *E. coli* protein groups **(top)**. Log2 protein group fold changes (Mix A/Mix B) plotted against log2 mean protein intensity in Mix B **(bottom left)**, and kernel density estimates (KDE) of the fold changes **(bottom right)**, for the **(a)** 120, **(b)** 145, **(c)** 160, and **(d)** 200* SPD methods. Dashed lines indicate theoretical ratios. Protein groups were filtered for ≥60% data completeness within each mix (n = 5 per mix type). **\*** At 3 min active gradient length, throughput becomes limited by the autosampler wash rather than separation time. 200 SPD thus only reflects the theoretical throughput, once the autosampler wash speed is increased accordingly.

**Figure S3:**
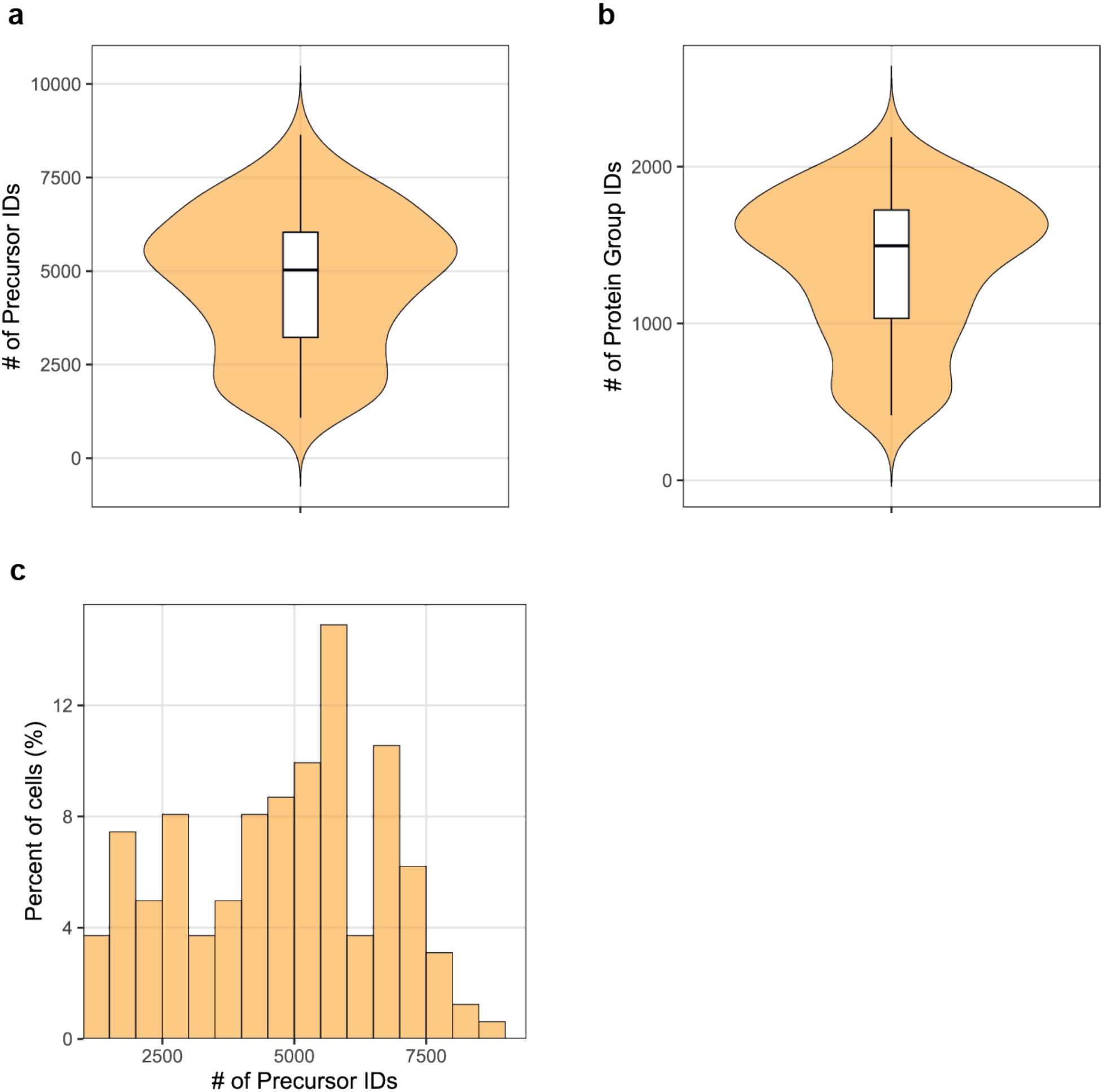
Analysis depth distribution of filtered single cells from the primary glioblastoma TME (n = 158). **(a,b)** Violin plots of **(a)** precursor and **(b)** protein group identifications of measured single cells. **(c)** Histogram of the precursor identification distribution across measured single cells.

**Figure S4:**
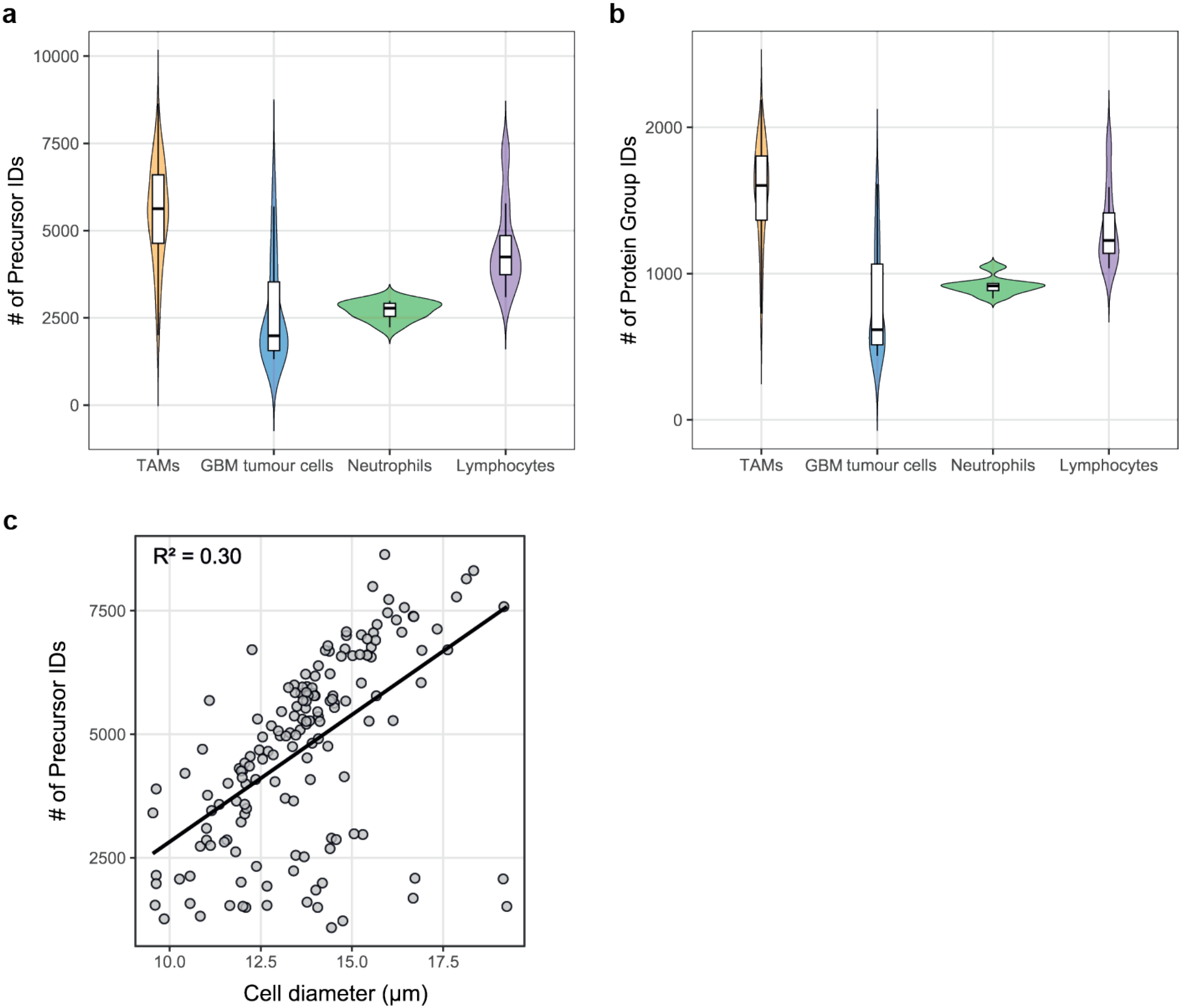
Cell-type-resolved analysis of the glioblastoma tumour microenvironment (TME; n = 158). **(a,b)** Violin plots of the number of (a) precursor and **(b)** protein group identifications per annotated cell type (n = 115 tumour-associated macrophages/microglia, 27 glioblastoma (GBM) tumour cells, 8 neutrophils, 8 lymphocytes). **(c)** Number of precursor identifications plotted against cell diameter for all cells without cell type annotation.

